# nf-core/stampseq: a Nextflow pipeline for STAMP analysis

**DOI:** 10.64898/2026.12.04.771166

**Authors:** Aravind Sundaravadivelu, Luiz H. Maniero, Eric R. Kofman, Shuhao Xu, Gene W. Yeo, Eduardo da Veiga Beltrame, Kristopher W. Brannan

## Abstract

**Motivation:** STAMP (Surveying Targets by APOBEC-Mediated Profiling) enables antibody-free, sequencing-based readout of RNA-protein interactions and translational activity by recording protein binding as C-to-U editing events in RNA. Analyzing STAMP data requires chaining several independent tools for alignment, edit calling, false-positive filtering, cluster identification, and meta-transcriptomic annotation. These tools were developed as standalone applications optimized for specific steps, which currently requires users to manually integrate them into a sequential workflow. Consolidating these steps into a unified workflow streamlines reproducible STAMP analysis.

**Results:** We present nf-core/stampseq, a Nextflow pipeline that unifies the analysis of both RBP-STAMP and Ribo-STAMP datasets in bulk and single-cell modes. nf-core/stampseq integrates two orthogonal edit-calling strategies into a single interface, applies a common, fully configurable filtering framework to their output, and optionally identifies significant edit clusters.

**Availability and implementation:** nf-core/stampseq is available under the MIT license from GitHub: https://github.com/nf-core/stampseq and the development version used to benchmark results is archived on Zenodo at https://doi.org/10.5281/zenodo.24605138. The pipeline has been accepted into the nf-core community project, where future releases will occur.

## Introduction

Determining which RNAs a protein binds, and which RNAs are actively translated, is central to understanding post-transcriptional gene regulation (1). Conventional approaches such as CLIP and ribosome profiling rely on immunoprecipitation or nuclease footprinting, require large amounts of input material, and are difficult to apply at single-cell resolution (2, 3). STAMP-based methods circumvent these limitations by fusing an RNA-editing enzyme to a protein of interest, so that proximity of the fusion protein to an RNA molecule is recorded directly in the transcript as a C-to-U (read out as C>T) edit (4). Two principal variants are in use: in RBP-STAMP, the deaminase is fused to an RNA-binding protein, and the resulting edit clusters mark the protein’s binding footprint; in Ribo-STAMP, the deaminase is fused to a ribosomal protein, and edits accumulate across transcripts in proportion to their ribosomal engagement, providing a proxy for translational activity. Because the readout is simply a base change in standard RNA-seq reads, both variants are compatible with 10x Genomics single-cell chemistry, opening the door to cell-type-resolved measurement of RNA–protein interaction and translation with short- and long-read sequencing (4–6).

Extracting a trustworthy set of STAMP-induced edits from high-throughput sequencing data requires: alignment; per-sample library strandedness determination, to correctly orient reads to their parent transcript so that C>T edits are accurately called; calling of candidate edit sites; removal of false positives arising from germline SNPs, sequencing error, multi-allelic positions, and non-genic background; and for RBP-STAMP, statistical identification of contiguous edit clusters that constitute a binding site. Each of these steps has a dedicated implementation, traditionally operating as independent modules. MARINE (6) and SAILOR (7) call edits using different statistical models and are distributed as separate containers with different input requirements; FLARE (8), which identifies significant edit clusters, is a Snakemake workflow that consumes SAILOR output specifically; metaPlotR (9) handles metagene annotation independently of all of them. Users must therefore assemble a bespoke workflow by hand, and, critically, filtering criteria can vary based on the specific biological question, making it challenging to standardize comparisons across different studies. A unified workflow ensures filtering parameters are systematically documented and consistently applied.

Here we present nf-core/stampseq, a Nextflow pipeline (10) that resolves these issues by integrating the complete STAMP analysis path into a single, version-controlled, portable workflow. nf-core/stampseq uses the nf-core template (11, 12), which enforces a standardized code structure, containerized software provisioning, and reproducible execution. To our knowledge, nf-core/stampseq is the first pipeline to support RBP-STAMP and Ribo-STAMP, in both bulk and single-cell modes, with two orthogonal edit callers behind a common interface and a user-configurable filtering framework applied to their output data.

## Materials and methods

### Overview of the nf-core/stampseq pipeline

nf-core/stampseq accepts FASTQ or aligned BAM files, specified through a comma-separated samplesheet, and operates in one of two modes selected with `--mode`.

In bulk mode, we trim FASTQ input with fastp (13) and align it to the reference genome with STAR (14) using a pre-built index. In single-cell mode, 10x Genomics FASTQ input is processed with CellRanger (15), producing a barcode-tagged BAM. In either mode, pre-aligned BAM files may be supplied directly, allowing users to use their own aligner. Library strandedness is inferred per sample from the aligned reads using RSeQC `infer_experiment.py` (16) against a BED6 gene file. A library is classified as forward or reverse stranded if the respective read fraction is *≥* 0.75 (otherwise treated as unstranded), and this assignment is propagated automatically to all downstream edit-calling steps. This removes a common and consequential source of user error: because the STAMP C>T signal is strand-dependent, an incorrect strandedness assignment silently inverts the edit-calling logic. Strandedness may alternatively be set explicitly via `--strandedness`.

Edit calling is performed by one or both of two independent callers, toggled with `--run_marine` and `--run_sailor` (Fig. 1):

- **MARINE** (6) performs direct, count-based detection of edit sites and is the only caller supported in single-cell mode, where it operates per cell barcode using the `CB` tag assigned by CellRanger. In bulk mode, MARINE output is accompanied by gene-level quantification with featureCounts (17), enabling edit counts to be normalized to expression.
- **SAILOR** (7) applies a Bayesian model to assign a posterior confidence to each candidate edit site and is available in bulk mode only. SAILOR is executed as its bundled Snakemake workflow, invoked as a single Nextflow process; this preserves the upstream implementation exactly rather than reimplementing its statistics, at the cost of a Snakemake dependency.

**Fig. 1.**
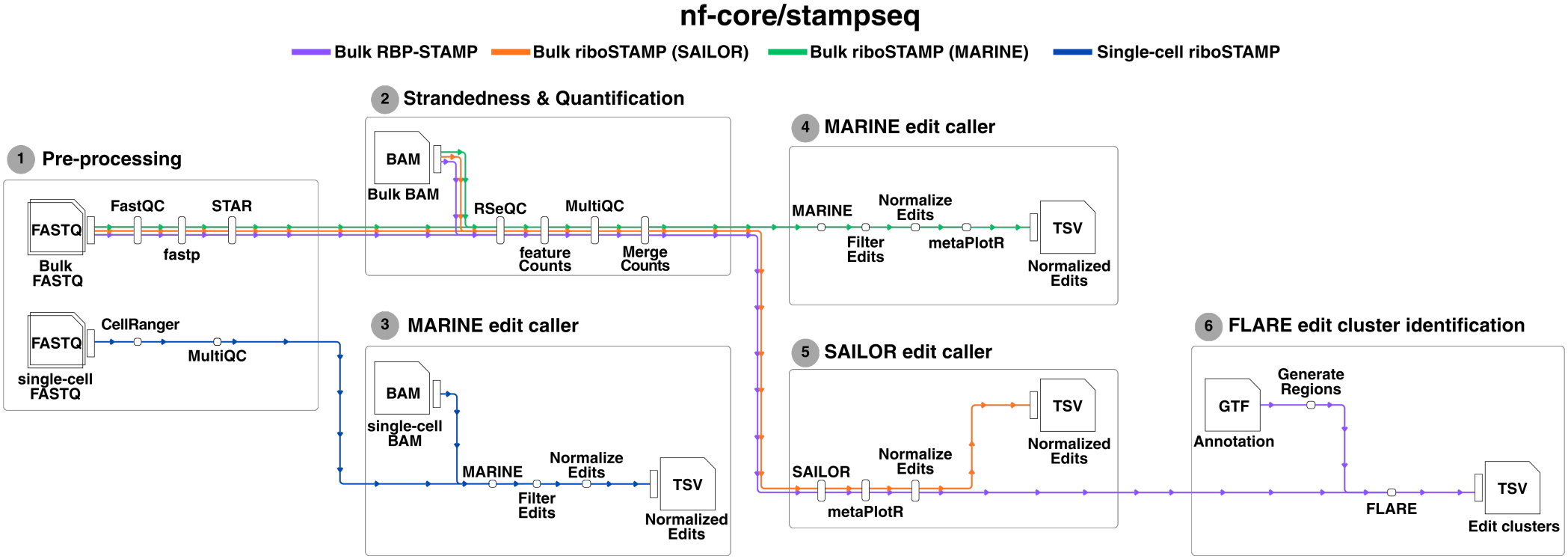
The nf-core/stampseq pipeline. Pipeline schematic. Bulk FASTQ are trimmed (fastp, FastQC) and aligned with STAR; 10x single-cell FASTQ are processed with Cell Ranger. Strandedness is inferred per sample (RSeQC) and propagated downstream. Edits are called by MARINE and/or SAILOR, normalized to expression, annotated, and clustered with FLARE for RBP-STAMP. Colored tracks mark the four run modes (legend): single-cell Ribo-STAMP, bulk Ribo-STAMP via MARINE, bulk Ribo-STAMP via SAILOR, and bulk RBP-STAMP. MultiQC aggregates QC across steps.

Running both callers on the same samples in a single execution provides an orthogonal check on edit calls: sites recovered by both a count-based and a Bayesian model are the highest-confidence subset. The concordance between them is itself informative about data quality and can be compared by the user downstream.

For RBP-STAMP data, FLARE (8) may additionally be enabled (`--run_flare`) to identify statistically significant edit clusters, which correspond to protein binding sites. FLARE operates on SAILOR output and therefore requires `--run_sailor`. Like SAILOR, it is executed as its native Snakemake workflow. FLARE partitions the transcriptome into sliding windows (`--flare_window_size`, default 30 bp), tests each for enrichment of edits, filters at a user-specified FDR (`--flare_fdr`, default 0.1), and merges adjacent significant windows within `--flare_max_merge_dist` (default 15 bp) into clusters. Since constructing the genome-level region set required by FLARE is both slow and storage-intensive (*∼* 8–10 GB), it can be built once and supplied with `--flare_regions` to make it reusable across all runs with the same annotation, or generated on the fly from the GTF. FLARE’s edit-fraction mode is an opt-in feature, as the regions of interest for that analysis are experiment-specific and are better defined by the user downstream and can run separately.

Finally, the metagene distribution of the edit sites retained in the 5′ UTR, CDS, and 3 ′ UTR is calculated with a metaPlotR Python implementation (9), using a built-in genePred annotation selected by `--genome` (hg19, hg38, hg38_V44, mm10, or mm39) or a user-supplied file. A MultiQC (18) report aggregates quality metrics across all samples and steps. Although nf-core/stampseq defaults to `--edit_type C>T`, other types of edits such as `A>G` may be selected to support ADAR-based editing, and the choice propagates consistently through the entire pipeline. ADAR-based editing was not evaluated in this study.

### Edit identification and filtering

The dominant analytical challenge in STAMP data is not detecting candidate edits but discriminating deaminase-induced edits from a large background of germline variation and technical artifacts. nf-core/stampseq implements this as an explicit, ordered, individually toggleable filter cascade, so that the exact criteria applied to any result are documented in the pipeline parameters.

In bulk mode, four filters are applied in sequence: removal of multi-allelic positions, at which more than one alternative base is observed and which are therefore unlikely to reflect a single deamination process (`--filter_bulk_multiallelic`); removal of sites overlapping dbSNP (19), which are presumed germline (`--filter_bulk_dbsnp`); removal of sites whose editing fraction exceeds `--max_frac` (default 0.1), on the reasoning that STAMP editing is sub-stoichiometric and that near-homozygous sites are far more consistent with an unannotated SNP or a mapping artifact (`--filter_bulk_max_frac`); and removal of sites falling outside any annotated gene feature (`--filter_bulk_unannotated`).

In single-cell mode, an analogous five-filter cascade operates at barcode resolution, additionally requiring a minimum number of edited reads at a site summed across all cells (`--min_count`, default 3; set by `--filter_sc_min_count`) to suppress sites supported only by sporadic single-cell noise.

Base and read quality thresholds are applied upstream of filtering in both bulk and single-cell modes (`--min_base_quality`, default Q30; `--min_read_quality`, default 255, matching Cell-Ranger’s convention of assigning MAPQ 255 to uniquely mapped reads). These flags should be changed with a user supplied value if using another aligner.

### Implementation and run performance

nf-core/stampseq is implemented in Nextflow following the nf-core template and guidelines. The pipeline has been accepted into the nf-core community project, where upcoming official releases will be hosted and maintained. Every process is containerized, and the pipeline runs unmodified under Docker or Singularity/Apptainer. The modular structure means that individual analyses can be disabled where they are not relevant to a given experiment, for example: `--run_flare false` for Ribo-STAMP data, where edit clusters are not the quantity of interest, which conserves computational power and time.

## Results

To confirm that nf-core/stampseq reproduces published results, we applied it to two public datasets: RBFOX2 RBP-STAMP data from GSE155729 (4) and single-cell Ribo-STAMP data from GSE314058 (6). Bulk RBP-STAMP data were processed from raw FASTQ files, aligned to GRCh38, and analyzed in bulk RBP-STAMP mode using SAILOR and FLARE. Single-cell Ribo-STAMP reads were aligned to the mouse reference genome (mm10) with Cell Ranger, and the resulting BAM files were processed in single-cell Ribo-STAMP mode using MARINE. Edit sites above a confidence threshold of 0.9 from uninduced, low-doxycycline and high-doxycycline samples of RBFOX2-STAMP were retained and metagene profiles were generated for these sites (Fig. 2A). The metagene distribution of retained edits followed the same dose-dependent pattern, with a 26-fold increase in total retained edit sites under high induction (n = 149,484) and near-background in the uninduced sample (n = 5,687). Motif analysis of FLARE-identified clusters was performed with HOMER (20) with an FDR below 0.1 and a cluster score above 0.9. Motif enrichment was assessed against a background of cluster positions shuffled within the matching genomic regions as described previously in (4). UGCAUG was the top-ranked de novo motif in both induced conditions (low and high), with greater enrichment in the high-dox condition. In the uninduced control no motif dominated: the top three motifs spanned two orders of magnitude, and the highest-ranked was a low-complexity poly-U element. To further validate this motif using an orthogonal method, we compared it against the motif derived from an ENCODE RBFOX2 eCLIP experiment (ENCSR987FTF) (21), obtained from RBP-ark, a public repository of ENCODE eCLIP data (22) processed with SKIPPER (23), and observed close agreement between the two motifs. For the single-cell data, edits were called by MARINE and the analysis was restricted to the barcodes of cells retained in the original study. Applying the coverage and edit filters described in the paper, we obtained C>T edit fractions of 56.9%, 56.8%, and 60.1% across the three replicates, compared to the 65%, 62%, and 63% originally reported (6), respectively (Fig. 2C-E). We attribute this to differing parameter configurations in MARINE and differences in the tool versions. Across all replicates, the total edits per cell were closely correlated with the published per-cell values (Pearson r > 0.99, Spearman *ρ* > 0.96; Fig. 2F, H, J). However, the mean EPR was approximately 1.3 times higher, consistent with differing parameter configurations used during MARINE edit calling (Fig. 2G, I, K). These results demonstrate highly consistent edit fractions, edit correlations, and EPR distributions across all three replicates. Together, these results show that nf-core/stampseq reproduces both published analyses starting from raw FASTQ. For the bulk RBP-STAMP data it recovers the expected dose-dependent editing profile and the canonical RBFOX2 motif, which is independently supported by the eCLIP-derived motif. For the single-cell data it recovers the same per-cell editing structure, with the offset in absolute edit rates explained by differences in MARINE tool versions and parameter configurations rather than by differences in the workflow. In both cases the analysis required only a samplesheet and a single command.

**Fig. 2.**
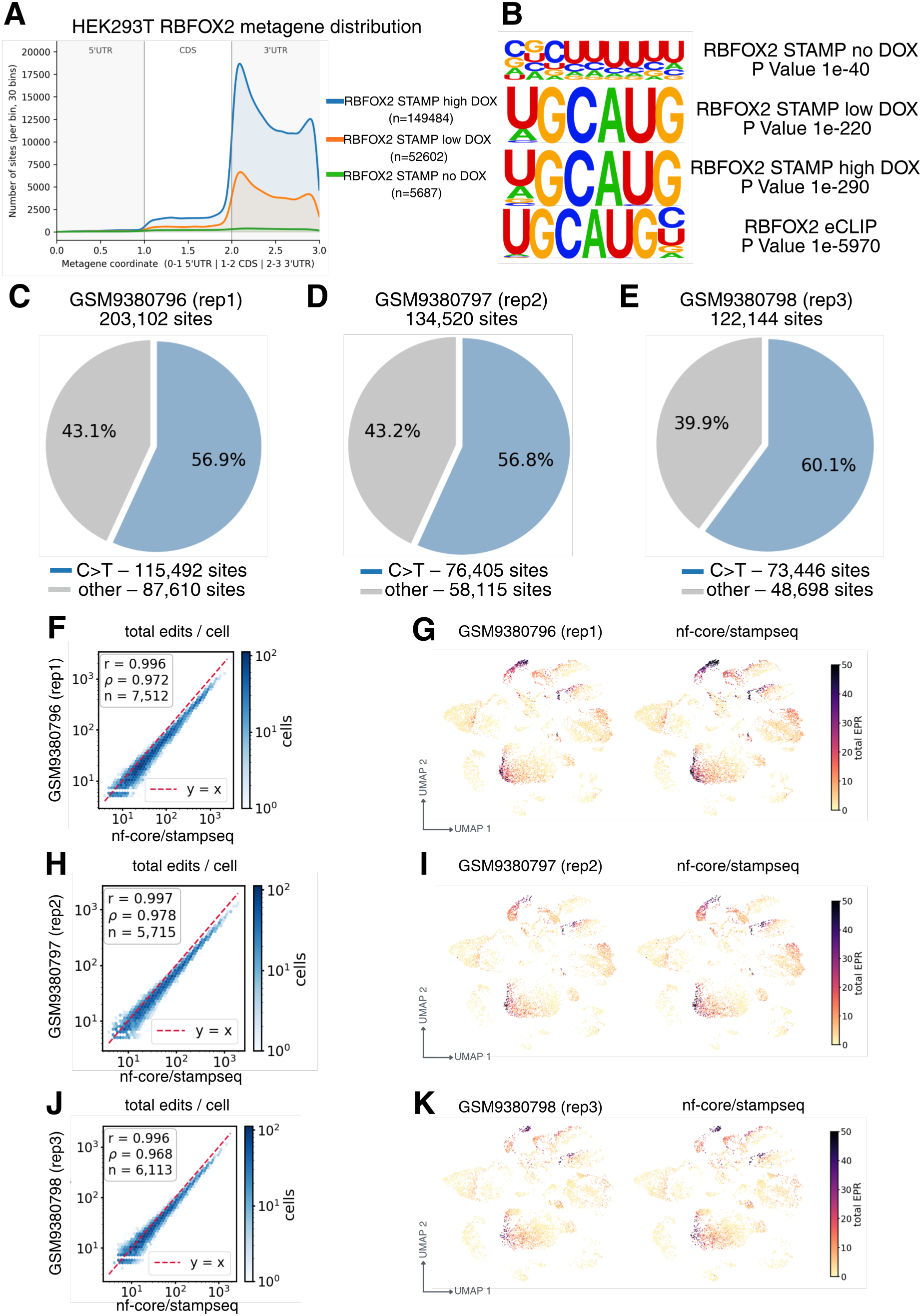
Validation of nf-core/stampseq against published data. **A**. Metagene distribution of RBFOX2-STAMP edits (confidence *>* 0.9) across 5′UTR, CDS and 3′UTR, 30 bins per region, for high DOX (*n* = 149,484), low DOX (*n* = 52,602) and uninduced (*n* = 5,687) samples. **B**. Top-ranked *de novo* HOMER motifs for FLARE edit clusters in each condition, with the RBFOX2 eCLIP motif (ENCSR987FTF) shown for comparison. **C–E**. Edit-type composition of GSM9380796 (rep 1), GSM9380797 (rep 2) and GSM9380798 (rep 3) after filtering. **F, H, J**. Total edits per cell, nf-core/stampseq versus published calls for replicates 1–3; dashed line is *y* = *x*, color indicates cell density. **G, I, K**. Edits per read (EPR) projected onto the UMAP embedding of replicates 1–3, published (left) and nf-core/stampseq (right).

Both analyses were run on a Slurm-managed HPC cluster using Nextflow on a single Intel Xeon Gold node. The pipeline processed 3 bulk RBP-STAMP samples in 241.3 CPU-hours (6.6 h wall-clock time) and 3 single-cell Ribo-STAMP samples in 450.7 CPU-hours (9.5 h wall-clock time). Exact Nextflow versions and full per-process resource usage are provided in the nf-core execution reports (Supplementary Data).

## Conclusions and future perspectives

While powerful standalone tools exist for individual steps of STAMP analysis, researchers currently must develop custom scripts to connect them, which can introduce variability in filtering criteria across implementations. nf-core/stampseq addresses this in three respects. First, it is the only workflow we are aware of that handles Ribo-STAMP and RBP-STAMP, and bulk and single-cell data, within a single pipeline. Second, it exposes two methodologically orthogonal edit callers behind one interface, so that concordance between them can be assessed directly rather than requiring two independent analyses. Third, it makes the filtering cascade explicit, parameterized, and reportable, so that a STAMP result can be reproduced from the pipeline parameters and a pipeline release version (-r) alone. nf-core/stampseq was proposed to the nf-core community and accepted as an official nf-core pipeline. Because the bioinformatic analysis of RNA-editing–based methods is evolving rapidly, we anticipate that nf-core/stampseq will be updated as new callers and improved software versions become available. Planned extensions include support for long-read sequencing in both RBP-STAMP and Ribo-STAMP (6), and normalization against matched control samples to distinguish genuine binding sites from background editing (5). Because Nextflow runs across local machines, HPC clusters, and cloud environments, such updates propagate to all users without modification of the analysis code, providing a common framework that reduces technical variability between projects and institutions.

## Supporting information

Supplementary Data: nf-core execution reports

## AUTHOR CONTRIBUTIONS

A.S. and L.H.M. conceived the project, developed and implemented the pipeline, performed the validation analyses and benchmarking, generated the figures, and wrote the original manuscript. E.R.K. and S.X. developed upstream analysis tools and provided technical guidance on tool integration and methodology. G.W.Y. supervised E.R.K. and S.X. and provided resources and input on the manuscript. E.d.V.B. and K.W.B. conceived and supervised the project, acquired funding, and provided computational resources.

## ACKNOWLEDGEMENTS

This work was supported by NIH/NCI R01 CA284315, CEPI Award FP00007275, and CPRIT Award RR220017 to Dr. Kristopher W. Brannan; research funding from the Mohamed bin Zayed University of Artificial Intelligence (MBZUAI) to Dr. Eduardo Beltrame; and NIH/NHGRI R01 HG011864 to Dr. Gene W. Yeo.

We thank the members of the Brannan Lab at the Houston Methodist Research Institute for their ongoing feedback and support. We thank the members of the Yeo Lab at UC San Diego for developing the MARINE, SAILOR, and FLARE tools and for their valuable guidance on implementation.

We thank the nf-core community, especially Matthias Hörtenhuber, Jonathan Manning, James A. Fellows Yates and Olga Brovkina for welcoming us to the nf-core community. We would also like to thank the nf-core community for developing the nf-core infrastructure and resources for Nextflow pipelines. A full list of nf-core community members is available at https://nf-co.re/community.

We also acknowledge the use of the high-performance computing resources provided by Houston Methodist Research Institute and the computational resources provided by the CAMD cluster at MBZUAI for the development and validation of the pipeline.

## COMPETING FINANCIAL INTERESTS

No competing interests declared.

### DATA AVAILABILITY

No new experimental data were generated in this study. The bulk RBFOX2 RBP-STAMP and single-cell Ribo-STAMP datasets underlying this article are available in the NCBI Gene Expression Omnibus (GEO) and can be accessed with accession numbers GSE155729 and GSE314058, respectively. The ENCODE RBFOX2 eCLIP dataset is available in the ENCODE Portal and can be accessed with accession number ENCSR987FTF. The nf-core/stampseq pipeline is available at https://github.com/nf-core/stampseq and archived on Zenodo at https://doi.org/10.5281/zenodo.24605138.

