## Supplementary Data: nf-core execution reports for "nf-core/stampseq: a Nextflow pipeline for STAMP analysis": execution_report_sc_riboSTAMP_validation_run.html

[angry\_lorenz] Nextflow Workflow Report


Nextflow Report


- Summary
- Resources
- Tasks

[angry\_lorenz]

### Nextflow workflow report

#### `[angry_lorenz]` *(resumed run)*

Workflow execution completed successfully!

Run times
:   11-Nov-2026 10:45:55 - 11-Nov-2026 20:17:30
    (duration: **9h 31m 35s**)

17 succeeded

0 cached

0 ignored

0 failed (0 retries)

Nextflow command
:   ```
    nextflow run /condo/brannanlab/tmhaxs421/MARINE_NextFlow/nf-core-stampseq/main.nf -c /home/tmhaxs421/brannanlab/tmhaxs421/TCA_timepoint/GEO/Sammi_Nature_Paper/scripts/nextflow/sc_bam.config -resume -profile singularity --outdir /home/tmhaxs421/brannanlab/tmhaxs421/TCA_timepoint/GEO/Sammi_Nature_Paper/results --sailor_snakemake_path /cm/shared/apps/snakemake/9.13.4/bin/snakemake
    ```

CPU-Hours
:   `450.7`

Launch directory
:   `/condo/brannanlab/tmhaxs421/TCA_timepoint/GEO/Sammi_Nature_Paper/scripts/nextflow`

Work directory
:   `/condo/brannanlab/tmhaxs421/TCA_timepoint/GEO/Sammi_Nature_Paper/scripts/nextflow/work`

Project directory
:   `/condo/brannanlab/tmhaxs421/MARINE_NextFlow/nf-core-stampseq`

Script name
:   `main.nf`

Script ID
:   `3d635409ee0756ea075409728c367593`

Workflow name
:   `nf-core/stampseq`

Workflow version
:   `1.0.0dev`

Workflow description
:   A pipeline to process bulk and single cell ribo and RBP STAMP datasets

Workflow home page
:   https://github.com/nf-core/stampseq

Workflow session
:   `0261f70b-d0bb-4b79-9704-58ad5c06dd2a`

Workflow profile
:   singularity

Workflow container
:   `[CELLRANGER:nf-core/cellranger:9.0.1]`

Container engine
:   `singularity`

Nextflow version
:   version 26.10.3, build 14229 (20-10-2026 16:46 UTC)

## Resource Usage

These plots give an overview of the distribution of resource usage for each process.

#### CPU

- Raw Usage
- % Allocated

#### Memory

- Physical (RAM)
- Virtual (RAM + Disk swap)
- % RAM Allocated

#### Job Duration

- Raw Usage
- % Allocated

#### I/O

- Read
- Write

## Tasks

This table shows information about each task in the workflow. Use the search box on the right
to filter rows for specific values. Clicking headers will sort the table by that value and
scrolling side to side will reveal more columns.

Values shown as:

Human readable
Raw values

(tasks table omitted because the dataset is too big)

Generated by Nextflow, version 26.10.3
